# Acute Hypoxia as a Causal Manipulation of Cognitive Resources

**DOI:** 10.64898/2026.12.06.771747

**Authors:** Declan Grindrod, Nitin Yadav, Carsten Murawski, Michele Garagnani

## Abstract

Understanding the relation between cognitive resources and the quality of human decisions is crucial for all social sciences. Yet, few methods allow researchers to reliably manipulate available cognitive resources. Existing manipulations are often visible to participants or confound cognitive capacity with factors such as motivation and incentives. We validate acute normobaric hypoxia as a method to study the causal impact of reduced cognitive resources on behaviour. In a blinded, randomised within-subject trial *N* = 60 healthy volunteers completed several tasks at a simulated altitude of 3,000 m and under a placebo condition. Oxygen saturation fell by 11.42 percentage points. Performance deteriorated across attention, working memory, reaction time, and colour vision in proportion to each participant’s own desaturation. Crucially, participants remained at chance in identifying their condition. Higher cognitive functions, such as logical reasoning, were differentially affected depending on the basic cognitive processes on which they rely. These results provide insights to public and health safety in conditions that may affect oxygen saturation.

---

One of the key overarching assumptions across the behavioural and social sciences is that cognitive resources are limited, and therefore constraints on these resources shape behaviour. In economics, standard decision-making models assume that preferences are stable and agents have unbounded computational resources. On the other hand, neuroscience models postulate the efficient use of cognitive resources. At the same time, multiple disciplines have proposed various theories of bounded rationality that account for limited cognitive resources such as memory, attention, and computation (e.g., Kahneman, 2011; Page, 2022). To discriminate amongst different theoretical frameworks and their underlying assumptions, one requires a set of experiments where one can cleanly control the available cognitive resources and observe their effects. Although different manipulations of cognitive capacities have been suggested in the literature, none does so in a way that minimises other confounding factors such as motivation or incentives.

One of the most influential attempts was ego depletion, which proposed a general self-control resource that is consumed by exertion and whose exhaustion degrades subsequent performance and shifts economic behaviour (e.g., Baumeister et al., 1998). Meta-analysis initially supported the effect (Hagger et al., 2010), but that support was later argued to reflect publication bias (Carter and McCullough, 2014). Direct tests have failed to reproduce it (Alós-Ferrer et al., 2019) and subsequent meta-analyses (e.g., Carter et al., 2015; Hagger et al., 2016) further questioned the reliability and robustness of the effect. One can attribute these failures to two design features. First, the depleting task is transparent to participants since they are aware of performing something effortful. Hence, demand effects and beliefs about one’s own impairment cannot be separated from the impairment itself. Second, the level of self-control is not independently measured but rather inferred from the manipulation. Therefore, there is no way to check how effective the treatment was. Other manipulations, such as time pressure, sleep deprivation, and pharmacological agents, also face difficulties in isolating changes in cognitive resources from changes in motivation, arousal, and other confounding factors. Time pressure changes the cost of deliberating as well as the capacity to deliberate, whereas sleep deprivation alters motivation, mood, and arousal along with cognition and cannot be concealed from participants. The imposition of any cognitive load is apparent to participants by construction, thereby impeding clean within-subject comparisons. Focal brain stimulation acts locally, with contested effect sizes and limited external validity. Pharmacological agents have systemic side effects that participants might notice and may not affect cognitive resources uniquely. Furthermore, several of these manipulations are difficult to implement within subjects, reducing statistical power and making it harder to separate treatment effects from individual heterogeneity.

In this work, we propose and validate acute hypoxia as a better way to manipulate available cognitive resources while overcoming several of the limitations present in previous methods. The brain consumes roughly a fifth of the body’s oxygen while accounting for about two percent of its mass (Neil, 1966), so lowering inspired oxygen reduces one of the fundamental resources required for cognition. More importantly, humans cannot sense a drop in blood oxygen until symptoms become severe (Jamadar et al., 2025), so the manipulation is genuinely blinded rather than nominally so, and we further validate this in our investigation. Acute hypoxia is also reversible within minutes, allowing for a within-subject design in which each participant serves as their own control. Crucially, peripheral oxygen saturation provides a measure of treatment intensity for every participant, allowing us to monitor the physiological effects of the manipulation continuously and non-invasively.

Acute hypoxia also occurs in a wide range of naturalistic, clinical, and occupational settings. Reduced oxygen availability can arise from respiratory diseases, including asthma and long COVID, while exposure to bushfire smoke and ambient air pollution can lower blood oxygen saturation even in otherwise healthy individuals (e.g., DeMeo et al., 2004; Luttmann-Gibson et al., 2014). Pilots, miners, firefighters, emergency responders, and high-altitude workers may also make consequential decisions under conditions of reduced oxygen saturation. Because hypoxia may go unnoticed, these decision makers may be unaware that their cognitive capacity is compromised. The investigated manipulation is therefore simultaneously externally relevant, blinded, dosed, and reversible.

Despite its prevalence, the effects of acute hypoxia on human behaviour remain poorly understood. Although the physiological and exercise consequences of oxygen deprivation are studied extensively (e.g., Pugh, 1967), the cognitive literature is thin and fragmented by heterogeneous altitudes, exposure durations, task batteries and small samples (e.g., McMorris et al., 2017; Williams et al., 2019), and is typically not blinded. Empirical studies relating air quality to productivity and test scores suggest that the association might matter economically (Zivin and Neidell, 2012; Zhang et al., 2018), but they cannot claim causal identification or isolate a mechanism. More complex (e.g., economic) decision-making under hypoxia has received almost no direct attention.

## Methods

### Design

As Figure 1 shows, in this work, we recruited sixty healthy adults (29 female; mean age 26.5 years), each of whom completed two sessions at least two weeks apart, one breathing normal air (normoxia/placebo) and one under simulated 3,000 m altitude (hypoxia). The order was randomised and exactly counterbalanced, and all other conditions were kept identical.

**Figure 1:**
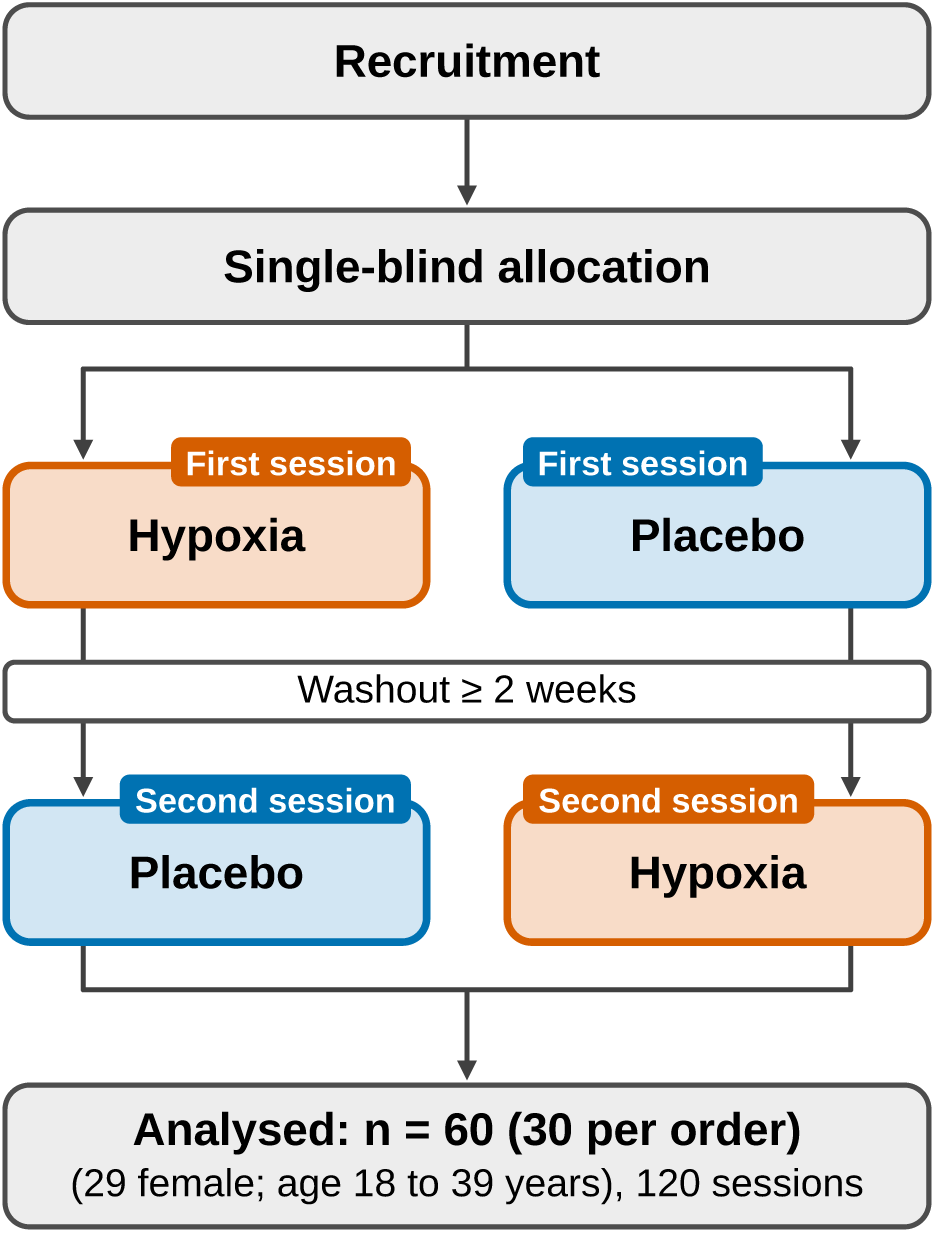
Study design.

Sessions were run individually, one participant at a time, under continuous supervision. Each session comprised the same computer-administered tasks spanning a wide range of cognitive functions, including selective and sustained attention, response inhibition, working memory, processing speed, cognitive flexibility, and colour vision, alongside established measures of more complex behaviour, including fluid reasoning and economic preferences (Falk et al., 2023, 2018). Oxygen saturation and pulse rate were continuously recorded.

### Participants

A total of 64 participants were recruited through digital and physical notice boards at The University of Melbourne (Parkville, VIC, Australia). Inclusion criteria required that participants were 18 to 40 years old, with no known chronic health issues (including clinically diagnosed mental health conditions), had eaten within four hours of their experimental session, had systolic and diastolic blood pressures between 90/60mmHg and 135/85mmHg, had peripheral blood-oxygen saturation (SpO_2_; the proportion of oxygenated haemoglobin measured by pulse oximetry) *≥* 98% and had a body weight of at least 60kg. These criteria were verified at the start of each session, with the exception of weight, which was measured during only the first session. Participants who had not eaten within four hours were provided with a small snack before inclusion. Four participants were excluded: 1 withdrawal, 2 non-native speakers significantly misunderstanding safety and task instructions, 1 exclusion due to hypertension. The participant excluded for hypertension was removed from the study during the inclusion check of their second session. The included participants (*N* = 60; 29 female) completed two sessions of the study, at least two weeks apart. The mean age of participants at inclusion was 26.47 years old (*sd* = 5.59 years, min 18, max 39). The mean duration between sessions was 19.5 days (*sd* = 10.2, min 13.9, max 65). Participants were compensated for their time at a rate of A$50 per session, made payable after their second session. Any exclusion led to a standard A$10 show-up-fee payment.

### Sample size

Sessions were run individually and under continuous supervision: each required medical screening on arrival, a ten-minute acclimatisation period, live monitoring of oxygen saturation and pulse throughout, and five minutes of observed recovery before the participant could leave. Data collection therefore proceeded one participant at a time, and the final sample of 60 participants represents 120 supervised sessions conducted between July 2025 and March 2026. The target sample size was set in the preregistration following a power analysis. The within-participant design has 80% power to detect a within-subject effect of *d_z_*= 0.37 at *α* = 0.05; the trial-level models that produce the reported estimates are considerably more sensitive.

### Experimental design

In this single-blind, within-subject experimental study, each participant completed one session under air approximating ambient oxygen levels (normoxia treatment) and one under air with reduced oxygen (hypoxia treatment), spaced at least two weeks apart to minimise memory effects. Each session involved a single subject. Sessions lasted between 40.7 and 79.8 minutes (median 56.8 min), with hypoxic sessions ranging from 40.7 to 79.8 minutes (median = 56.3 min) and normoxic sessions from 46.5 to 77.6 minutes (median = 57.4 min). Treatment order was determined prior to the start of data collection and counterbalanced across participants using random allocation, such that exactly half began with each treatment, ensuring that any order or carry-over effects were balanced across treatment conditions and did not bias treatment comparisons. The second session was completed under the alternate treatment. Task order was randomised and determined per participant prior to the start of the first session. The same task order was implemented during both sessions.

Data collection took place between July 2025 and March 2026, with 115 of the 120 included participants’ sessions completed before November 2025. This study was authorised by the University of Melbourne’s Human Research Ethics Committee under project number 30591 and was pre-registered on OSF https://osf.io/y9a7q.

#### Procedure

Upon arrival, participants were provided with the required documentation (plain language statement, consent form) before undergoing the inclusion checks, in order: SpO_2_ monitor placed on left thumb, four-hour meal check, blood pressure, weight. In addition to the data captured during the inclusion check, participant height was measured but was not an inclusion criterion. After these measurements and inclusion, the mask was placed over their mouth and nose then a ten-minute timer was initiated. This ten-minute acclimatisation period allowed participants to adjust to breathing through the apparatus and for the physiological effects of altered oxygen levels to be reflected in their measured SpO_2_. Participants wore the mask in both treatments, in order to blind them to the condition they were experiencing.

At the end of the acclimatisation period, participants started the experimental tasks. Upon completion, the breathing mask was removed while the oximeter ring was left in place. The researcher monitored participant stability and well-being over five extra minutes before allowing them to leave, irrespective of treatment to ensure participant safety and continued participant blindness. Any questions, including those concerning treatment-per-session, were answered at the end of the second session, if the participant inquired.

#### Materials

The altitudes for normoxic and hypoxic treatments were normobaric and simulated using the HYPOXICO HYP-123 altitude generator (Hypoxico Inc., New York, NY, USA). Participants wore the HYPOXICO-altitude mask during each session, with the HYP-123 parameters being changed per treatment. Oxygen delivery was controlled via the fraction of inspired oxygen (FiO_2_), defined as the proportion of oxygen in the inhaled gas mixture. At sea level, ambient FiO_2_ = 0.2095, reducing FiO_2_ below this level induces normobaric hypoxia by lowering the partial pressure of inspired oxygen, which reduces arterial oxygen tension (PaO_2_) and, consequently, peripheral oxygen saturation (SpO_2_). The normoxia treatment was set to FiO_2_ = 0.199 (19.9% oxygen) at an equivalent altitude of 410m (manufacturer’s estimations while using the HYPOXICO High Altitude Adaptor). The hypoxia treatment was set to FiO_2_ = 0.121 (12.1% oxygen) at an equivalent altitude of 3,000m (manufacturer’s estimations while using the HYPOXICO High Altitude Adaptor). The levels of oxygen in the modified air supplied by the HYP-123 were verified using the Maxtec Handi+ oxygen sensor. Readings confirmed the manufacturer’s estimations. Participants’ peripheral blood-oxygen saturation was measured using the Wellue O2Ring and was worn by participants for the entire duration of both sessions, on their left thumb. Wearing on the thumb is a design feature of this oximeter, freeing the fingers for easy access to the keyboard (which is preferable during tasks on reaction time, for example). The oximeter’s built-in screen was obscured as to not unblind participants during the sessions. The participants’ vital signs were constantly monitored on the researcher’s computer using the live dashboard feature of Wellue/Viatom’s ViHealth macOS app, version 2.30.100.

#### Tasks

Each participant completed a total of 28 tasks. Task order was randomised for each participant but remained identical across the two sessions to avoid order-effects. We implemented two exceptions to this randomisation. First, the demographics survey was presented as the first task and only during the first session, meaning participants completed 27 tasks during session two. Second, our version of the Acute Mountain Sickness (AMS) questionnaire, which included the blinding question, was always presented as the final task. During the first session, participants completed the demographics survey during the ten-minute acclimatisation period. During the second session, participants spent the entire acclimatisation period as personal-time due to the absence of the demographics survey.

All tasks were coded in Unity (editor version 2022.3.30f1) and deployed for participants on a 2017 Apple iMac (21.5” 4K screen, running macOS 13.7.8). Tasks and their parameters are described in the Supplementary Materials file. Each task began with an instruction screen and ended with a prompt to proceed to the next task.

## Results

We report a summary of the pre-registered and explorative results below. We re-direct the reader to the Supplementary Materials for details about each task’s implementation and their respective analyses.

### The manipulation is effective and genuinely blind

Mean SpO_2_ (peripheral blood-oxygen saturation) fell from 97.5% under normoxia to 86.1% under hypoxia, a within-participant drop of 11.42 percentage points (*t*(57) = *−*21.06, *d* = 2.77, *P <* 0.001). All participants experienced a drop in average oxygen saturation, with individual falls from 1.4 to 21.4 percentage points, so the manipulation delivers both a large average dose and heterogeneous variation in that dose. Pulse rate rose by 10.0 bpm (*t*(57) = 7.67, *d* = 1.01, *P <* 0.001). Altitude-sickness like symptoms, which were measured at the end of the sessions, tracked the manipulation. The total Acute Mountain Sickness scores (Roach et al., 2018) were higher under hypoxia (AMS, mean 1.66 versus 0.85; Wilcoxon *P* = 0.002), as was self-reported dizziness and fatigue.

Crucially, blinding held despite those symptoms. As pre-registered, restricting to first-session responses, of the 22 participants who guessed they had received hypoxic air, 11 (50.0%) were correct (binomial *P* = 1.000) and across all first sessions 31 of 60 guesses were correct (51.7%, *P* = 0.897). Participants thus experienced a systematic drop in oxygen levels, while remaining at chance about guessing their own condition.

### Trends in saturation

In an exploratory analysis, we examined trends in saturation during the experiment. We observe a slow decline in saturation across the hypoxic session (*−*2.5 percentage points over 45 minutes). Under hypoxia, saturation fell by a further 0.54 points between the first and last third of a task’s trials, but even under normoxia saturation fell, albeit of a smaller magnitude (0.08; difference *−*0.46, *P <* 0.001). Gender, weight, height, BMI, and baseline SpO_2_ do not significantly predict de-saturation levels (all P-values above 0.100).

Since task order was randomised, it is then possible to separate overall session trends from changes within each task. We observe some within task dips in saturation. The dips were concentrated in the brief, rapidly paced response tasks, such as go/no-go (*−*1.5 SpO_2_ points in 35 seconds) and Flanker (*−*1.4). Longer tasks, such as the Raven’s Matrices, showed no statistically significant fall beyond the session trend. Participants who desaturated more over the session also dipped more within tasks (*r* = *−*0.29, *P* = 0.030). A systemic change this fast is compatible with changes in breathing patterns, i.e., less breathing while focusing on fast tasks, compared to a significant increase in consumed oxygen.

### Accuracy falls broadly, and in proportion to changes in oxygen

Following our pre-registration, we first report general results and then further highlight specific constructs of interest. The effect of hypoxia is estimated using random-effects panel model separately for every outcome on trial-level data with by-participant random intercepts (probit for accuracy, generalised least squares for continuous outcomes), first with the randomised treatment indicator and then with measured desaturation as a continuous dose.

Several of the considered outcomes show a significant treatment effect based on simple comparisons between the two conditions (see Fig. 2A). Most of them pertain to cognitive tasks and indicate an increase in mistakes, possibly due to inattention, carelessness, or impatience. Error rates rose on the Stroop (*d* = 0.30, *P <* 0.001; Stroop, 1935), Flanker (*d* = 0.25, *P <* 0.001; Eriksen and Eriksen, 1974), and on psychomotor vigilance false starts (PVT, *d* = 0.22, *P* = 0.032; Basner and Dinges, 2011). Other error increases are direct indications of changes in cognitive functions. We observe more errors in the Ishihara (*d* = 0.24, *P <* 0.001), which is a colour blindness test, replicating previous results which have indicated how hypoxia induces temporary difficulty in distinguishing colours. There is also an increase in mistakes in the go/no-go task (*d* = 0.22, *P* = 0.010; Verbruggen and Logan, 2008), suggesting a decrease in cognitive control, as well as a decrease in accuracy in the digit span (*d* = 0.15, *P* = 0.016; Jones and Macken, 2015) and n-back (*d* = 0.10, *P* = 0.037; Jaeggi et al., 2008) indicating a deterioration in working memory. Furthermore, we observe a significant decrease in performance in the Digit Symbol Substitution (*d* = 0.25, *P <* 0.001; Jaeger, 2018) and Raven’s Matrices (*d* = 0.09, *P* = 0.043; Raven et al., 1998) tasks, which suggest a significant deterioration of sustained and selective attention, working memory, and fluid intelligence, respectively. We do also observe a statistically significant change in overall performance in the cognitive reflection test (*d* = 0.31, *P* = 0.007), which is mostly due to an increase in the proportion of intuitive errors (*d* = 0.31, *P* = 0.015; Alós-Ferrer et al., 2016). These results suggest that accuracy, which has a different interpretation and meaning across the different tasks, systematically deteriorates under hypoxia.

**Figure 2:**
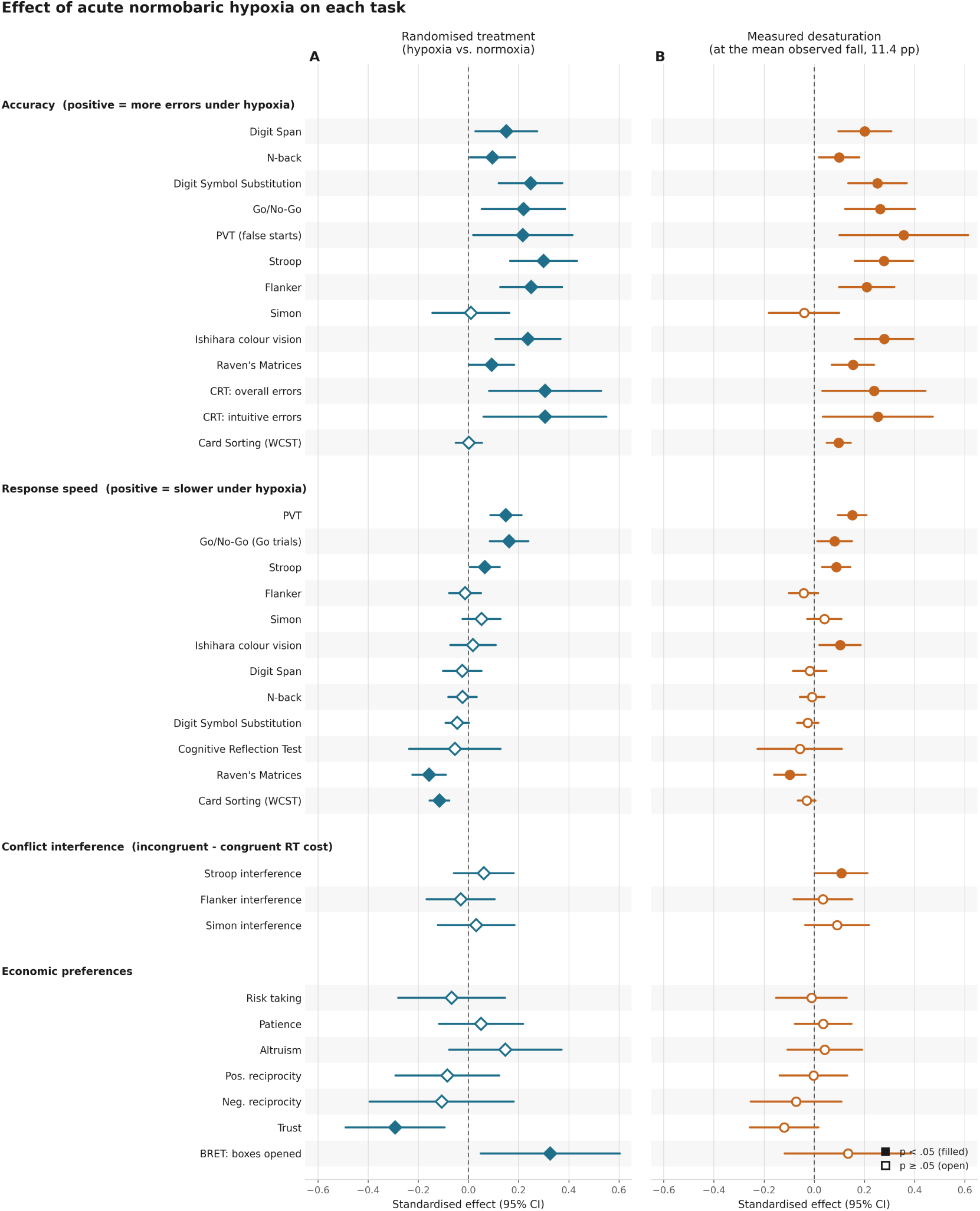
Effect of acute hypoxia on every task. (**A**) Treatment contrast (hypoxia versus normoxia). (**B**) The fitted SpO_2_ slope evaluated at the mean fall the manipulation actually produced (11.42 percentage points). Estimates are from random-effects panel models on trial-level data with by-participant random intercepts (probit for accuracy, generalised least squares for continuous outcomes), standardised to report Cohen’s *d*; bars are 95% confidence intervals. *N* = 60 participants in (A) and 58 in (B). Filled markers denote *P <* 0.05.

We observe a systematic effect of acute hypoxia on response times, but the effect is not as unidirectional as for accuracy. In particular, responses slowed on the psychomotor vigilance task (*d* = 0.15, *P <* 0.001), the go/no-go task (*d* = 0.16, *P <* 0.001) and the Stroop task (*d* = 0.07, *P* = 0.031). However, responses *quickened* on Raven’s Matrices (*d* = *−*0.16, *P <* 0.001) and card sorting (*d* = *−*0.12, *P <* 0.001; Greve, 2001). In this sense, participants were slower under hypoxia on tasks with a short, externally paced response window (e.g., Ishihara, Stroop, psychomotor vigilance, Simon) and faster on the two self-paced problem-solving tasks (e.g., card sorting, Raven’s Matrices).

Because there is heterogeneity in the individual response to being exposed to the same simulated altitude, i.e., different oxygen saturation levels under hypoxia across individuals, we can use differences in SpO_2_ levels between conditions as a proxy for treatment intensity. The change in behaviour as a function of SpO_2_ differences between conditions is visible in the raw data (Fig. 3). Pooling accuracy across the twelve tasks and plotting it against the saturation measured in that same session gives a slope of *−*0.31 SD per 10 percentage-point fall (*r* = 0.48, *P <* 0.001), and the participant-level lines show that the movement is within-person rather than a comparison of different people. In general, the two measures, binary treatment vs. SpO_2_ differences, are broadly equivalent (median ratio 1.04; Fig. 2B). The two cases where the different ways of studying the effect of hypoxia diverge are informative. Card sorting accuracy shows no treatment effect (*d <* 0.01) yet one of the strongest dose effects (*d* = 0.098, *z* = 4.06). This is compatible with the treatment average being diluted by participants who desaturated little, and only the dose specification recovers the effect. Conversely, the response times effects are roughly twice as large under the treatment contrast as under the dose contrast, implying that part of hypoxia’s effect on reaction times is not carried linearly by saturation.

**Figure 3:**
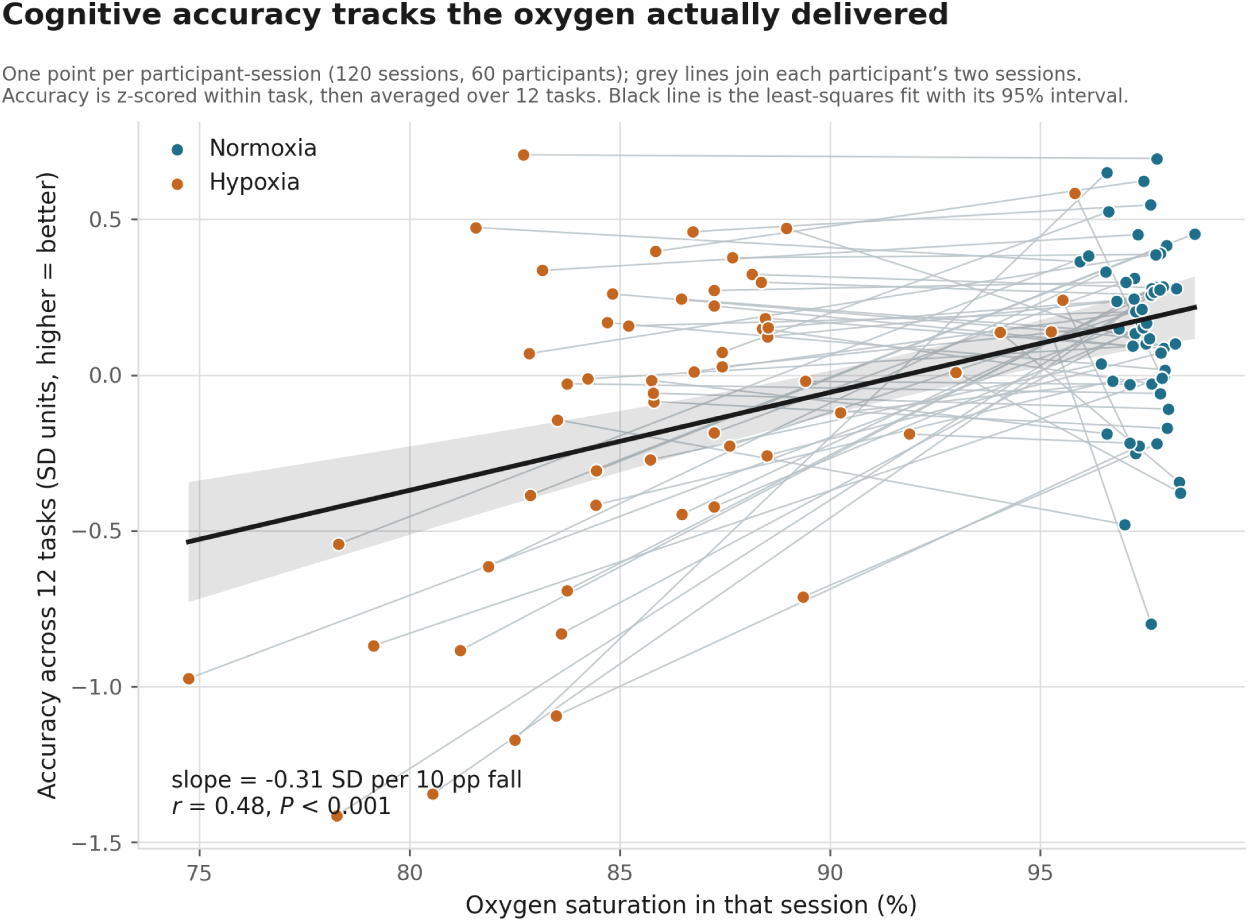
Composite cognitive accuracy against the oxygen saturation measured in that session. One point per participant-session (120 sessions, 60 participants); grey lines join each participant’s two sessions, so the within-person movement is separable from the cross-sectional gradient. Accuracy is z-scored within task and averaged over the twelve accuracy measures, oriented so that higher is better. Black line is the least-squares fit with its 95% interval.

### Conflict interference is unaffected

We reported a significant increase in response times in one of the three conflict paradigms (i.e., Stroop). However, the interesting outcome in these tasks is conflict interferences, the difference in reaction times of correct answers between congruent and incongruent trials. We fitted a random-effects panel model of log response time with congruency, treatment and their interaction, and recovered three quantities by linear combination: the congruency effect under each condition and the change between them. The congruency effect is present throughout, as one would expect in these tasks. This is true under normoxia, it is +0.049 log units in the Stroop task (*z* = 2.86), +0.059 in the Flanker task (*z* = 2.94) and +0.079 in the Simon task (*z* = 2.81), but it also remains significant under hypoxia in all three (*z* = 4.19, 2.25 and 3.37). The change between conditions due to hypoxia, however, is indistinguishable from zero in every case: +0.025 (*z* = 1.00), *−*0.013 (*z* = *−*0.45) and +0.016 (*z* = 0.40), respectively. When accounting for SpO_2_ differences, the Stroop interference effect grows by +0.038 log units per 10 percentage-point fall (*z* = 2.06, *P* = 0.039), which might be suggestive of an increase in cognitive interference, but this interpretation warrants caution as it is found only in one of the three tasks we implemented. Hypoxia therefore degrades accuracy on these tasks without measurably enlarging the interference they are designed to induce and measure.

### Personality and preferences were unaffected

The 44-item Big Five Inventory (Benet-Martínez and John, 1998) was administered in both sessions. As one would expect, no trait statistically significantly changed under the treatment contrast (smallest *P* = 0.054, for conscientiousness). We would not expect less than an hour of hypoxia to move a stable disposition, but one might have observed a change in how the questionnaire was answered rather than what it measures.

A more interesting question is the reverse reading. If personality does not respond to hypoxia, it may still condition how strongly hypoxia affects behaviour. Correlating each participant’s trait score measured under normoxia, so that the moderator is not itself exposed to the treatment, with their hypoxia-induced change in composite accuracy, neuroticism predicts a larger loss (*r* = *−*0.27, *P* = 0.044), while conscientiousness and agreeableness point towards partial protection (*r* = +0.22 and +0.21). Baseline accuracy is a confound here, because a participant who performs well under normoxia has more room to fall (*r* = *−*0.47, *P <* 0.001), but the traits are close to uncorrelated with baseline performance and partialling it out sharpens rather than removes the associations; neuroticism reaches *r* = *−*0.35 (*P* = 0.007). While this analysis is exploratory it hints toward the idea that more conscientious individuals might be partially protected against hypoxia because they are generally more motivated to participate and ‘’do well” in the study. However, participants scoring higher in neuroticism might be more vulnerable to hypoxic cognitive decline as they might be even less attentive to the instructions and tasks.

Among the preference measures we implemented, only BRET, a measure of risk aversion (*d* = 0.33, *P* = 0.021) and a measure of trust (*d* = *−*0.29, *P* = 0.004) displayed a statistically significant effect with respect to the binary treatment effect. However, no significant changes in preference measures are observed under the SpO_2_ specification. As for personality traits, preferences are supposed to be somehow stable, so we would not expect a change due to hypoxia. However, some preference shifts have been reported in the literature under ego depletion (e.g., Achtziger et al., 2015, 2016), none of which is reproduced here.

These results should be taken with a word of caution. The preference measures we implemented yield exactly one observation per participant per session, while the cognitive tasks yield a median of 30 trials per session. In this sense, while the preference instruments are well validated (Falk et al., 2023, 2018), they were validated for ordering individuals in large surveys not for experimental implementations. Hence, the lack of an effect might be due to low power and it cannot be reliably interpreted as lack of evidence.

### Correlated working memory impairments

The task-level results show that hypoxia degrades several basic capacities at once, but not whether it is the same participants who are affected across tasks. It is then natural to ask whether impairments observed in each of the tasks are correlated to each others. Three measures speak to this directly: digit span accuracy, the score in the n-back task, and Digit Symbol Substitution accuracy. Their hypoxia-induced changes are indeed correlated across participants (*r* = 0.49, *P <* 0.001 between digit span and the n-back; *r* = 0.46, *P <* 0.001, between the n-back and digit symbol; *r* = 0.36, *P* = 0.005 between digit span and digit symbol). Mutual independence is also decisively rejected (*χ*^2^(3) = 32.2*, P <* 0.001). A structural model in which a single latent change drives all three measures further supports this hypothesis, with standardised loadings of 0.80 on the n-back, 0.62 on digit span and 0.58 on Digit Symbol Substitution (all *P <* 0.001; coefficient of determination 0.74). Hypoxia therefore does not produce a set of separable deficits, but one common impairment expressed in all three tasks which broadly aim at measuring the same construct, i.e., working memory.

### Higher-order deficits are inherited through basic processes

We next used the basic cognitive tasks to ask how the deficit propagates to more complex decisions. To investigate these effects we use a directed acyclic graph (Pearl, 2009; Textor et al., 2016) (see Fig.4A for a graphical representation). In the graph, randomised hypoxia lowers saturation. Saturation acts on five basic measures and also directly on three complex tasks, and the basic measures feed the complex tasks. The five basic measures are n-back discrimination (Jaeggi et al., 2008; Snodgrass and Corwin, 1988), digit span (Jones and Macken, 2015), psychomotor vigilance false starts (Basner and Dinges, 2011), go/no-go commission errors (Verbruggen and Logan, 2008) and Digit Symbol Substitution (Jaeger, 2018). Stable participant characteristics (e.g., personality, baseline performance) act on everything and with exactly two sessions per participant they are differenced out.

**Figure 4:**
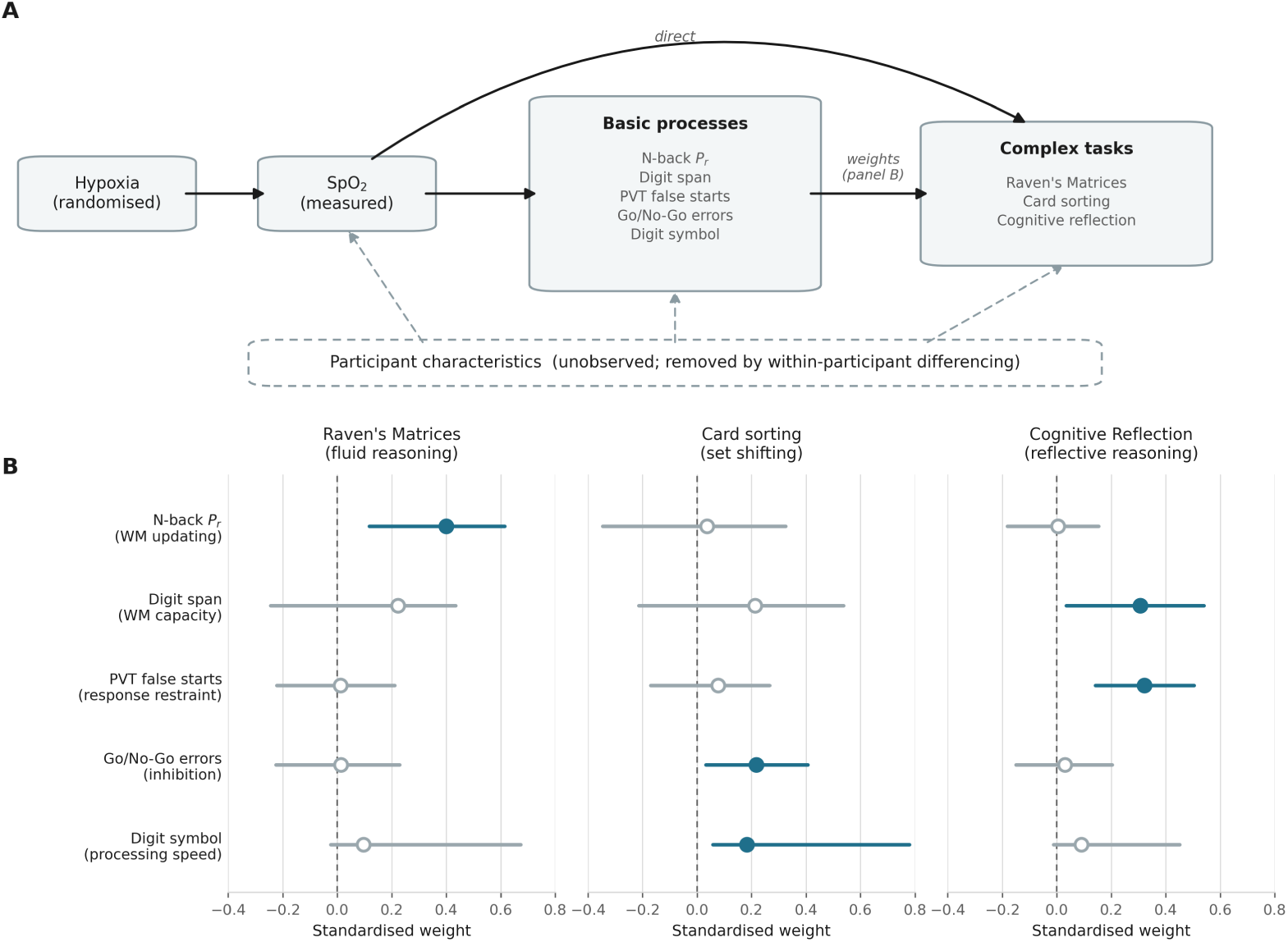
Predicting changes in complex tasks using basic processes. (**A**) Causal graph. Randomised hypoxia lowers measured saturation, which acts on five basic processes and directly on three complex tasks; the basic processes feed the complex tasks. Unobserved stable participant characteristics (dashed) act on saturation and on every outcome, and are removed by within-participant differencing. (**B**) Standardised weights from a simultaneous regression of each complex task’s hypoxia-induced change on the concurrent change in all five basic measures. Circles show randomised-contrast estimates (*N* = 59) with 95% participant-bootstrap intervals (10,000 replicates); filled circles indicate intervals which do not contain the zero.

This identification delivers two main interesting results. The first is that different complex tasks rely on different cognitive constructs, as measured by simpler tasks. Changes in performance in Raven’s matrices are predicted by changes in the n-back task (*b* = 0.40), while accuracy in the card-sorting task is predicted by a combination of changes in performance in the go/no-go (*b* = 0.22) and digit symbol task (*b* = 0.18). Finally, changes in performance in the CRT are predicted by changes in digit span (*b* = 0.31) and PVT false starts (*b* = 0.32, a simple proxy for vigilance and sustained attention).

The other interesting result derived from the directed graph is that changes in basic processes completely capture the variation in performance in some of the more complex tasks. For fluid reasoning, the direct effect of hypoxia on Raven’s Matrices was indistinguishable from zero once the basic processes were included (direct = +0.04, *P* = 0.717; total indirect = *−*0.18). The same held for cognitive reflection (Alós-Ferrer et al., 2016) (direct = +0.003, *P* = 0.930; total indirect = *−*0.23). In this sense, performance in the more complex tasks seems to be directly derivable from (changes in) performance of a mixture of cognitive processes as measured by simpler tasks.

## Discussion

Acute normobaric hypoxia meets, in a single procedure, the requirements that have defeated previous manipulations of cognitive resources. It is potent (*d* = 2.77), undetectable (participants at chance of guessing in which condition they are), within-subject and reversible, leaves incentives and task demands untouched, and its effect can be quantified using a continuous variable (SpO_2_). The combination of these properties makes the investigation of the effects of acute hypoxia on behaviour causal.

Participants were measurably impaired across attention, working memory, speed and colour vision while remaining at chance in a direct guess about their condition. Moreover, this manipulation allows us to identify the mechanisms through which some behaviour is affected. Fluid reasoning fails through a decrease in working-memory; set shifting fails through a decrease in processing speed; reflective reasoning fails through a decrease in response restraint. The measurement of personality traits, and economic preferences, did not differ across conditions.

Since oxygen is a necessary resource for cognition, the results presented in this work provide unique insights on the causal effects of manipulating cognitive resources. Firstly, the effects are not homogeneous. When exposed to the same condition, different participants display a different saturation level, which results in a heterogeneous effect of hypoxia on behaviour. In some explorative analyses we have shown that stable personality characteristics moderate the effect of hypoxia, providing ‘’resistance” for more conscientious people and worse effects for more neurotic ones.

Secondly, the effect is not linear. The reported differences between the binary, treatment variable analysis compared to using the continuous measure of de-saturation suggest that the effect of hypoxia on behaviour occurs after a certain threshold. A limitation of this work is the infeasibility of finding this threshold. Such identification would require a tailored experiment which randomises exposure (i.e., simulated altitude) to participants in order to disentangle the heterogeneous resistance to hypoxia from its behavioural effects.

Third, the reported results provides some evidence for the existence of a common cognitive resource, but the result is nuanced. The same people are impaired across tasks, that impairment is related to desaturation, and, crucially, more complex tasks inherit the changes from basic processes they rely upon. However, against the idea of a common cognitive resource is that complex tasks recruit different basic processes, while a single depleted resource would in principle predict the same, or very similar, weights across basic processes. In this sense, hypoxia causes a common, dose-related degradation that appears simultaneously across basic capacities within the same participant, and higher-order tasks inherit it through those capacities. However, the complex tasks draw on them selectively, so the shared component is not a single interchangeable resource. That is, less oxygen, means less cognitive resources, but, even within the same individual and hence for the same decrease in cognitive resources, performance in different tasks is not decreased by the same magnitudes, which suggests that not all cognitive processes are impaired in the same way. However, these results are, to our knowledge, the first of their kind, and we present them as provisional, to be further investigated and confirmed in future works.

Fourth, the size of the effect of decreasing saturation by an average of 11.42 points is comparable to other manipulations of cognition. In a meta-analysis Lowe et al. (2017) show that sleep restriction (mean of 4 hours of sleep per night for 10 nights) impair performance across different tasks with a very comparable magnitude (*d* = *−*0.38 to our overall *d* = *−*0.31) compared to our limited exposure to acute hypoxia. Similarly, in a meta-analysis of acute alcohol intoxication Spinola et al. (2022) show again a very similar effect (*d* = *−*0.30 for a mean BAC of about 0.06%), in particular regarding impairment to working memory. Interestingly, at least one study by Riedel et al. (2021) has shown that acute alcohol intoxication (80 mg% arterial BAC, 0.08%, by intravenous infusion) does not impair cognitive control, as measured with Stroop interference, but impairs Stroop performance, which is the same pattern of results we find for hypoxia, i.e., no significant changes to Stroop effect, but an increase in mistakes and a slow down in response times.

Deepening our understanding of the impact of hypoxia on behaviour is fundamental. Reduced oxygen availability is a common condition rather than an exotic one. It arises with air pollution and bushfire smoke, at altitude, in aviation, during sleep in obstructive sleep apnoea, in acute and chronic respiratory disease, and it is exacerbated by air pollution. Furthermore, in each of these settings the people affected go on working, driving, treating patients and deciding. What the present results establish is what such exposure does to behaviour. Accuracy falls across crucial cognitive processes (e.g., attention and working memory), and the size of the loss tracks how much oxygen each participant actually lost, which suggest stronger deficits will further impair cognitive functions. Moreover, the deficit is not confined to one faculty: it influences several basic capacities, which in turn affect more complex decisions. Crucially, it is not felt: participants were measurably impaired while guessing their condition at chance, and an impairment that is imperceptible cannot be self-regulated. Someone who does not notice a deficit will not slow down, defer a decision or ask for a second opinion, and the settings where oxygen is depressed are often those where errors are consequential. Decision quality under these conditions therefore has to be protected by measurement rather than by self-assessment, and saturation is one of the few cognitively relevant states that can be monitored continuously, cheaply and non-invasively.

## References

Achtziger, A., Alós-Ferrer, C., and Wagner, A. K. (2015). Money, Depletion, and Prosociality in the Dictator Game. Journal of Neuroscience, Psychology, and Economics, 8(1):1–14.

Achtziger, A., Alós-Ferrer, C., and Wagner, A. K. (2016). The Impact of Self-Control Depletion on Social Preferences in the Ultimatum Game. Journal of Economic Psychology, 53:1–16.

Alós-Ferrer, C., Garagnani, M., and Hügelschäfer, S. (2016). Cognitive reflection, decision biases, and response times. Frontiers in Psychology, 7.

Alós-Ferrer, C., Ritschel, A., García-Segarra, J., and Achtziger, A. (2019). Habituation Does Not Rescue Depletion: Two Tests of the Ego-depletion Effect. Journal of Economic Psychology, 75:102122.

Basner, M. and Dinges, D. F. (2011). Maximizing sensitivity of the psychomotor vigilance test (PVT) to sleep loss. Sleep, 34(5):581–591.

Baumeister, R. F., Bratslavsky, E., Muraven, M., and Tice, D. M. (1998). Ego Depletion: Is the Active Self a Limited Resource? Journal of Personality and Social Psychology, 74(5):1252–1265.

Benet-Martínez, V. and John, O. P. (1998). Los cinco grandes across cultures and ethnic groups: Multitrait-multimethod analyses of the Big Five in Spanish and English. Journal of Personality and Social Psychology, 75(3):729–750.

Carter, E. C., Kofler, L. M., Forster, D. E., and McCullough, M. E. (2015). A series of meta-analytic tests of the depletion effect: Self-control does not seem to rely on a limited resource. Journal of Experimental Psychology: General, 144(4):796.

Carter, E. C. and McCullough, M. E. (2014). Publication Bias and the Limited Strength Model of Self-Control: Has the Evidence for Ego Depletion been Overestimated? Frontiers in Psychology, 5:1–11.

DeMeo, D. L. et al. (2004). Ambient air pollution and oxygen saturation. American Journal of Respiratory and Critical Care Medicine, 170:383–387.

Eriksen, B. A. and Eriksen, C. W. (1974). Effects of noise letters upon the identification of a target letter in a non-search task. Perception & Psychophysics, 16:143–149.

Falk, A., Becker, A., Dohmen, T., Enke, B., Huffman, D., and Sunde, U. (2018). Global evidence on economic preferences. Quarterly Journal of Economics, 133:1645–1692.

Falk, A., Becker, A., Dohmen, T., Huffman, D., and Sunde, U. (2023). The preference survey module: A validated instrument for measuring risk, time, and social preferences. Management Science, 69(4):1935–1950.

Greve, K. W. (2001). The WCST-64: A standardized short-form of the Wisconsin card sorting test. The Clinical Neuropsychologist, 15(2):228–234.

Hagger, M. S., Chatzisarantis, N. L., Alberts, H., Anggono, C. O., Batailler, C., Birt, A. R., Brand, R., Brandt, M. J., Brewer, G., Bruyneel, S., et al. (2016). A multilab preregistered replication of the ego-depletion effect. Perspectives on Psychological Science, 11(4):546–573.

Hagger, M. S., Wood, C., Stiff, C., and Chatzisarantis, N. L. (2010). Ego Depletion and the Strength Model of Self-Control: A Meta-Analysis. Psychological Bulletin, 136(4):495.

Jaeger, J. (2018). Digit symbol substitution test: The case for sensitivity over specificity in neuropsycho-logical testing. Journal of Clinical Psychopharmacology, 38(5):513–519.

Jaeggi, S. M., Schmid, C., Buschkuehl, M., and Perrig, W. J. (2008). Differential age effects in load-dependent memory processing. *Aging*, Neuropsychology, and Cognition, 16(1):80–102.

Jamadar, S. D., Behler, A., Deery, H., and Breakspear, M. (2025). The metabolic costs of cognition. Trends in Cognitive Sciences, 1:1–15.

Jones, G. A. and Macken, W. J. (2015). Questioning short-term memory and its measurement: Why digit span measures long-term associative learning. Cognition, 144:1–13.

Kahneman, D. (2011). Thinking, Fast and Slow. Farrar, Straus and Giroux, New York.

Lowe, C. J., Safati, A., and Hall, P. A. (2017). The neurocognitive consequences of sleep restriction: A meta-analytic review. Neuroscience and Biobehavioral Reviews, 80:586–604.

Luttmann-Gibson, H. et al. (2014). Short-term effects of air pollution on oxygen saturation in a cohort of senior adults in steubenville, oh. Journal of Occupational and Environmental Medicine, 56:149–154.

McMorris, T., Hale, B. J., Barwood, M., Costello, J., and Corbett, J. (2017). Effect of acute hypoxia on cognition: A systematic review and meta-regression analysis. Neuroscience & Biobehavioral Reviews, 74:225–232.

Neil, E. (1966). Peripheral receptors concerned in the response to hypoxia. In Cardiovascular and Respiratory Effects of Hypoxia: International Symposium, Kingston, Ont., June 1965, page 110. Karger Medical and Scientific Publishers.

Page, L. (2022). Optimally Irrational: The Good Reasons We Behave the Way We Do. Cambridge University Press.

Pearl, J. (2009). Causality: Models, Reasoning, and Inference. Cambridge University Press, Cambridge, 2nd edition.

Pugh, L. G. C. E. (1967). Athletes at altitude. The Journal of Physiology, 192:619.

Raven, J., Raven, J. C., and Court, J. H. (1998). Manual for Raven’s Progressive Matrices and Vocabulary Scales. Section 4: The Advanced Progressive Matrices. Harcourt Assessment, San Antonio, TX.

Riedel, P., Wolff, M., Spreer, M., Petzold, J., Plawecki, M. H., Goschke, T., Zimmermann, U. S., and Smolka, M. N. (2021). Acute alcohol does not impair attentional inhibition as measured with Stroop interference scores but impairs Stroop performance. Psychopharmacology, 238(6):1593–1607.

Roach, R. C., Hackett, P. H., Oelz, O., Bärtsch, P., Luks, A. M., MacInnis, M. J., and Lake Louise AMS Score Consensus Committee (2018). The 2018 Lake Louise acute mountain sickness score. High Altitude Medicine & Biology, 19(1):4–6.

Snodgrass, J. G. and Corwin, J. (1988). Pragmatics of measuring recognition memory: Applications to dementia and amnesia. Journal of Experimental Psychology: General, 117(1):34–50.

Spinola, S., De Vita, M. J., Gilmour, C. E., and Maisto, S. A. (2022). Effects of acute alcohol administration on working memory: a systematic review and meta-analysis. Psychopharmacology, 239(3):695–708.

Stroop, J. R. (1935). Studies of interference in serial verbal reactions. Journal of Experimental Psychology, 18(6):643–662.

Textor, J., van der Zander, B., Gilthorpe, M. S., Liśkiewicz, M., and Ellison, G. T. H. (2016). Robust causal inference using directed acyclic graphs: the R package ‘dagitty’. International Journal of Epidemiology, 45(6):1887–1894.

Verbruggen, F. and Logan, G. D. (2008). Automatic and controlled response inhibition: Associative learning in the go/no-go and stop-signal paradigms. Journal of Experimental Psychology: General, 137(4):649–672.

Williams, T. B., Corbett, J., McMorris, T., Young, J. S., Dicks, M., Ando, S., Thelwell, R. C., Tipton, M. J., and Costello, J. T. (2019). Cognitive performance is associated with cerebral oxygenation and peripheral oxygen saturation, but not plasma catecholamines, during graded. Experimental physiology, 104(9):1384–1397.

Zhang, X., Chen, X., and Zhang, X. (2018). The impact of exposure to air pollution on cognitive performance. Proceedings of the National Academy of Sciences, 115:9193–9197.

Zivin, J. G. and Neidell, M. (2012). The impact of pollution on worker productivity. American Economic Review, 102:3652–3673.

