## Appendix for "Acute Hypoxia as a Causal Manipulation of Cognitive Resources"

#### 1 Tasks

##### Acute Mountain Sickness Questionnaire

Participants completed a modified version of the Lake Louise Acute Mountain Sickness Questionnaire (Roach et al., 2018), in which the standard clinical functional score was replaced with a free-text item. The first four items assessed headache, nausea, dizziness, and fatigue, each rated on a 4-point scale from 0 (*absent*) to 3 (*severe*), by clicking the corresponding on-screen button. The fifth item asked participants to type a free-text response describing how any symptoms had affected their performance during the session; the standard clinical functional score, which this replaced, asks how symptoms affected activities on a 0–3 scale ranging from *not at all* to *required evacuation to a lower altitude*; response options that are not ecologically valid in a laboratory hypoxia context. The sixth and final item served as a manipulation check, asking participants to identify their treatment condition by clicking the corresponding on-screen button. Items were presented in fixed orde.

##### Altruism

The following 2 items were drawn from the preference survey module (Falk et al., 2023).

###### A10 – Self-Report.

Participants completed a single self-report item assessing willingness to donate to charity. The question read: *“How do you assess your willingness to share with others without expecting anything in return, in the context of charity?”* Responses were provided on a numerical scale from 0 (*completely unwilling to share*) to 10 (*very willing to share*).

###### A11 – Hypothetical Donation.

Participants completed a single hypothetical donation task. They were presented with the following scenario: *“Imagine the following situation: you won 1,000 Dollars in a lottery. Considering your current situation, how much would you donate to charity?”* Participants entered a whole dollar amount between 0 and 1000 via keyboard.

##### Big Five Personality Inventory

Participants completed the 44-item Big Five Inventory (Benet-Martínez and John, 1998), measuring the five personality dimensions of Extraversion, Agreeableness, Conscientiousness, Neuroticism, and Openness to Experience. Each item presented a brief personality descriptor prefaced with *“I see myself as someone who…”*

and participants responded using a 5-point Likert scale ranging from 1 (*Disagree strongly*) to 5 (*Agree strongly*) by clicking the corresponding on-screen button. Items were presented in fixed order.

#### BRET: Bomb Risk Elicitation Task

Participants were presented with a $10\times10$ grid of 100 boxes, one of which concealed a bomb, and were asked to enter a bid between 1 and 100 representing the number of boxes they wished to open (Crosetto and Filippin, 2013). Following their response, a number was drawn uniformly at random from 1 to 100; if the participant's bid was strictly less than the drawn number, they avoided the bomb (200 ms green feedback flash), otherwise the bomb was triggered (200 ms red feedback flash). The task consisted of a single trial.

#### Card Sorting Task

Participants completed a card sorting task inspired by the Wisconsin Card Sorting Test (Greve, 2001), comprising 64 trials with a 15-minute time limit. The trial sequence was identical across all participants and sessions, having been pre-generated offline using Python prior to the Unity build; the resulting card list was loaded at runtime from a static file. Trials were constructed such that the target card shared exactly one attribute with at least three of the four reference cards, ensuring each trial had an unambiguous correct answer under any of the three sorting rules. On each trial, a target card was displayed at the bottom of the screen alongside four reference cards at the top. Each card depicted one to four symbols of a single shape (circle, cross, star, or triangle) in a single colour (green, blue, yellow, or red), such that the four reference cards differed from one another on all three dimensions. Participants were required to press the number key (`1`–`4`) corresponding to the reference card they believed matched the target according to the current sorting rule (shape, colour, or quantity). The sorting rule was not disclosed and had to be inferred from feedback: correct responses produced a 200 ms green flash and incorrect responses a 200 ms red flash, each followed by a 500 ms fixation cross. The initial rule was drawn randomly from the three possible rules at the start of the task. The rule then changed without warning after five correct responses had accumulated since the most recent rule change, with the replacement rule drawn randomly from the two remaining options; incorrect responses did not affect the counter of correct answers. A countdown timer was visible on screen throughout the task, and response time was recorded in milliseconds from stimulus onset to answer submission.

#### CRT: Cognitive Reflection Test

Participants completed three numeracy problems drawn from the Cognitive Reflection Test (Alós-Ferrer et al., 2016), presented one at a time in randomised order: a postcard-and-pen price problem, a machine-and-tyre production problem, and a pig-trading profit problem. Each problem was displayed as text and participants entered their numerical answer via keyboard, pressing `Enter` to submit.

#### Demographics Questionnaire

Participants completed a 15-item demographics questionnaire covering faculty affiliation (optional), country of birth, nationality, highest educational qualification, age, ethnicity, sex, marital status, number of children, blood type, home language, mental health diagnoses, linguistic background, long-term health conditions, and smoking status. Responses were collected via on-screen buttons with predefined options; items requiring free-text input (age, blood type, nationality if “Other”, ethnicity if “Other”, home language if not English, and mental health diagnosis if applicable) used a text entry field. Age responses were validated to fall within the range 18–40. Demographic data were recorded under participant IDs only, with no personally identifying information collected.

#### Digit Span

Participants completed 18 trials of a forward digit span task (Jones and Macken, 2015), comprising three predetermined sequences at each span length from 2 to 7 digits, administered in ascending order of span length, with identical sequences used across all participants. Each trial began with a 500 ms fixation cross, followed by a 300 ms blank interval before the first digit appeared. Digits were displayed individually at the centre of the screen for 700 ms each, separated by a 300 ms blank interstimulus interval. On the answer entry screen, participants were reminded of the length of the sequence before typing their response and pressing `Enter` to submit.

#### DSST: Digit Symbol Substitution Task

Participants completed a Digit Symbol Substitution Task (DSST) (Jaeger, 2018). Participants were presented with a reference key displaying nine digit-symbol pairs at the top of the screen, and a target symbol at the bottom. They were required to press the number key (`1`–`9`) corresponding to the matching digit in the reference key. Incorrect responses triggered a 500 ms red flash and the stimulus remained unchanged until a correct response was given; correct responses triggered a 500 ms green flash before advancing to the next symbol. The task lasted 90 seconds, and the score was the total number of correct responses.

#### Discounting / Patience

The following 2 items were drawn from the preference survey module (Falk et al., 2023).

##### D2 – Staircase Procedure.

> Participants completed five sequential binary choice trials to measure intertemporal discounting using an adaptive staircase procedure. On each trial, participants chose between receiving $100.00 today or a larger delayed payment to be received in 12 months. All participants began with the same first question, in which the delayed amount was $153.80. Each subsequent delayed amount was determined adaptively by a branching decision tree of 31 possible values ranging from $103.00 to $214.60, selected based on the participant's prior choices.

##### D4 – Self-Report.

> Participants completed a single self-report item assessing general patience and willingness to delay gratification. The question read: *“Compared to most people, how willing are you to give up something that is beneficial for you today in order to receive a greater benefit in the future?”* Responses were provided on a numerical scale from 0 (*not willing at all*) to 10 (*absolutely willing*), entered via keyboard and submitted by pressing `Enter`.

#### Flanker Task

Participants completed 30 trials of an Eriksen Flanker task (Eriksen and Eriksen, 1974). On each trial, a sequence of five letters was presented on-screen alongside a fixation cross, and participants were required to respond to the central letter by pressing `F` (for X or C) or `J` (for V or B) on their keyboard. Trials were congruent (all five letters identical; $n = 20$) or incongruent (flanking letters differed from the central letter; $n = 10$), presented in a randomised order. Each trial had a 2-second response window; correct responses produced a 330 ms green fixation cross, incorrect responses or timeouts produced a 660 ms red fixation cross, after which the next trial began with a 500 ms fixation cross.

#### Go/No-Go Task

Participants completed 30 trials of a Go/No-Go task (Verbruggen and Logan, 2008), comprising 20 Go trials and 10 No-Go trials presented in a randomised order. On each trial, either a green “GO” rectangle or a red “NO GO” rectangle was displayed at the centre of the screen. Participants were instructed to press `Spacebar` as quickly as possible in response to the Go stimulus, and to withhold any response to the No-Go stimulus. Each stimulus remained on screen for up to 2 seconds; trials were separated by a 300 ms blank interstimulus interval, preceded at the start of the task by a 500 ms fixation cross.

#### Ishihara Colour Vision Test

Participants completed 12 trials of an adapted Ishihara colour vision test, presented in a randomised order. Stimuli were dot-pattern plates. On each trial, a dot-pattern plate was displayed containing an embedded C-shape oriented in one of four directions (up, down, left, right). Participants were required to identify the orientation of the C-shape using the corresponding arrow key on the keyboard. Each image was displayed for a maximum of 3 seconds, after which the trial timed out and was recorded as no response. Trials were separated by a 500 ms fixation cross, and response time was recorded in milliseconds from stimulus onset to answer submission. A countdown timer was displayed on screen during each trial, providing participants with a visible indication of the remaining response time.

#### N-back Task

Participants completed an N-back (N=2) task (Jaeggi et al., 2008) in which capital letters were presented one at a time at the centre of the screen. Each letter was displayed for 1 second, followed by a 2500 ms blank interstimulus interval. Participants were required to press `Spacebar` whenever the current letter matched the letter presented two trials earlier, and to withhold any response otherwise. Each participant was randomly assigned one of five pre-defined 41-trial letter sequences. The response window was active only while the letter was on screen; correct responses produced a 200 ms green flash and incorrect responses a 200 ms red flash.

#### PVT: Psychomotor Vigilance Task

Participants completed a Psychomotor Vigilance Task (PVT) (Basner and Dinges, 2011) lasting 3 minutes. On each trial, a large blue rectangle was displayed at the centre of the screen. After a random foreperiod drawn uniformly from 2 to 10 seconds, the rectangle changed colour to orange, and participants were required to press `Spacebar` as quickly as possible. Reaction time was displayed on screen for 1 second following each response. Premature responses made before the colour change were recorded as false starts and prompted an error message. The number of trials varied across participants as a function of the randomly generated foreperiods. No timer was visible to participants, and response time was recorded in milliseconds from stimulus onset to answer submission.

#### Raven’s Progressive Matrices

Participants completed 36 items from Raven’s Progressive Matrices (Raven et al., 1998), presented in fixed order. Each item displayed a matrix of symbols with one entry missing, accompanied by eight numbered response options. Participants selected their answer by pressing the corresponding number key (`1`–`8`) on the keyboard. A 10-minute countdown timer was visible on screen throughout the task; the task ended when all 36 items were completed or when the time limit elapsed. The 36 items were all taken from Set II of Raven’s Advanced Progressive Matrices.

#### Reciprocity

The following 4 items were drawn from the preference survey module (Falk et al., 2023).

##### Positive Reciprocity

###### PR9 – Gift Exchange Scenario

Participants completed a hypothetical gift exchange scenario. They were presented with the following situation: they had become lost in an unfamiliar city and a stranger had driven them approximately 20 minutes out of their way to help them reach their destination, equivalent to roughly $20 in taxi fare. Participants were asked how expensive a bottle of wine they would provide as a thank-you gift to this stranger, and selected from six options: $5, $10, $15, $20, $25, or $30. The selected value was recorded.

###### PR11 – Trust Game: Return Decision

Participants completed the second-mover role of a trust game. They first read instructions explaining that both players begin with $20; the first mover may transfer any whole-dollar amount from $0 to $20, which is tripled before being added to the second mover’s account, after which the second mover decides how much to return. Participants then responded to four hypothetical scenarios in which the first mover transferred $5, $10, $15, or $20, yielding second-mover account balances of $35, $50, $65, and $80, respectively. For each scenario, participants typed their intended return amount using the keyboard and submitted by pressing `Enter`; valid responses were non-negative integers not exceeding the available balance.

##### Negative Reciprocity

###### NR1 – Self-Report

Participants rated their general willingness to punish unfair behaviour on a single self-report item: *“Are you generally willing to punish unfair behaviour, even if it comes at a personal cost?”* Responses were recorded on an integer scale from 0 (*not willing at all to incur costs to punish unfair behaviour*) to 10 (*very willing to incur costs to punish unfair behaviour*) by typing a value and submitting by pressing `Enter`.

##### NR10 – Ultimatum Game: Minimum Acceptable Offer

Participants completed an ultimatum game minimum-acceptable-offer task. They were told that they and an anonymous stranger had jointly won $100, and that the stranger would propose how to split the money; if the participant rejected the offer, both parties would receive nothing. Participants indicated the minimum offer they would be willing to accept by typing a whole-dollar amount between $0 and $100 and submitting by pressing `Enter`. The minimum acceptable offer was recorded.

#### Risk

The following 2 items were drawn from the preference survey module (Falk et al., 2023).

##### R2 – Staircase Procedure

Participants completed five sequential binary choice trials to measure risk preferences using an adaptive staircase procedure. On each trial, participants chose between a lottery offering a 50% chance of winning $300 and a 50% chance of winning nothing, or a sure payment of a specified dollar amount. All participants began with the same first question, in which the sure payment was $160. Each subsequent sure payment was determined adaptively based on the participant’s prior response, navigating a branching decision tree of 31 possible values ranging from $10 to $310. Participants responded by clicking one of two on-screen buttons labelled “A: Lottery” and “B: Sure payment”.

##### R3 – Self-Report

Participants completed a single self-report item assessing general willingness to take risks. The question read: *“Generally speaking, do you consider yourself a person who is willing to take risks?”* Responses were provided on a numerical scale from 0 (*completely unwilling to take risks*) to 10 (*very willing to take risks*), entered via keyboard into an on-screen input field and submitted by pressing `Enter`.

#### Simon Task

Participants completed 20 trials of a Simon task. On each trial, the word “LEFT” or “RIGHT” appeared on either the left or right side of the screen, alongside a central fixation cross. Participants were required to respond based on the word’s meaning, pressing `F` for “LEFT” and `J` for “RIGHT”, regardless of the word’s on-screen position. Trials were congruent (word meaning matched screen position) or incongruent (word meaning mismatched screen position), generated randomly on each run. Each trial had a 4-second response window; correct responses produced a 300 ms green fixation cross and incorrect responses or timeouts a 300 ms red fixation cross, after which the next trial began with a 500 ms fixation cross.

#### Stroop Task

Participants completed 30 trials of a Stroop task (Stroop, 1935) in which the words “RED” or “GREEN” were displayed in either red or green font. Participants were required to identify the font colour rather than the word meaning, pressing `F` for green and `J` for red. Trials were equally split between congruent (word meaning matched font colour; $n = 15$) and incongruent (word meaning mismatched font colour; $n = 15$) conditions, presented in a randomised order. Each trial had a 5-second response window with a visible countdown timer; no feedback was provided. Trials were separated by a 500 ms fixation cross.

#### Trust

The following 2 items were drawn from the preference survey module (Falk et al., 2023).

##### T16 – Self-Report.

Participants completed a single self-report item assessing dispositional trust. They were asked to rate how well the following statement described them as a person: *“As long as I am not convinced otherwise, I assume that people have only the best intentions.”* Responses were provided on a numerical scale from 0 (*does not describe me at all*) to 10 (*describes me perfectly*), entered via keyboard and submitted by pressing `Enter`.

##### T24 – Trust Game: Initial Transfer.

Participants completed a single trial of a behavioural trust game as the first mover. After reading the same two-player game instructions as described in PR11, participants were asked how much they would initially transfer to the other player if placed in the position of the first mover. Valid responses were multiples of five between $0 and $20 (i.e., $0, $5, $10, $15, or $20). Responses were entered via keyboard and submitted by pressing `Enter`.

### 2 Results by task

#### 2.1 Stroop Task

**Measures.** Cognitive control.

**Table S1:** Stroop Task: descriptive statistics by treatment and model estimates. Cells are mean (SD) across participants of the participant-session mean.

| | Session means | | | Treatment | | | Diff. $\mathrm{SpO}_2$ | |
|---|---|---|---|---|---|---|---|---|
| Outcome | Normoxia | Hypoxia | $d_z$ | $d$ | $P$ | $P_{\mathrm{BH}}$ | $d$ | $P$ |
| Error rate | 0.037 (0.059) | 0.080 (0.199) | +0.21 | 0.299 | 0.000 | 0.000 | 0.278 | 0.000 |
| log response time (correct trials) | -0.629 (0.238) | -0.597 (0.314) | +0.09 | 0.065 | 0.031 | 0.074 | 0.087 | 0.002 |
| Congruency interference (log RT) | 0.058 (0.122) | 0.056 (0.165) | -0.01 | 0.061 | 0.318 | 0.690 | 0.108 | 0.039 |

#### 2.2 Flanker Task

**Measures.** Cognitive control.

**Table S2:** Flanker Task: descriptive statistics by treatment and model estimates. Cells are mean (SD) across participants of the participant-session mean.

| | Session means | | | Treatment | | | Diff. $\mathrm{SpO}_2$ | |
|---|---|---|---|---|---|---|---|---|
| Outcome | Normoxia | Hypoxia | $d_z$ | $d$ | $P$ | $P_{\mathrm{BH}}$ | $d$ | $P$ |
| Error rate | 0.063 (0.072) | 0.100 (0.099) | +0.32 | 0.250 | 0.000 | 0.001 | 0.209 | 0.000 |
| log response time (correct trials) | -0.601 (0.224) | -0.610 (0.219) | -0.04 | -0.013 | 0.676 | 0.690 | -0.043 | 0.151 |
| Congruency interference (log RT) | 0.064 (0.165) | 0.047 (0.158) | -0.08 | -0.031 | 0.652 | 0.690 | 0.035 | 0.561 |

#### 2.3 Simon Task

**Measures.** Cognitive control.

**Table S3:** Simon Task: descriptive statistics by treatment and model estimates. Cells are mean (SD) across participants of the participant-session mean.

| | Session means | | | Treatment | | | Diff. $\mathrm{SpO}_2$ | |
|---|---|---|---|---|---|---|---|---|
| Outcome | Normoxia | Hypoxia | $d_z$ | $d$ | $P$ | $P_{\mathrm{BH}}$ | $d$ | $P$ |
| Error rate | 0.060 (0.104) | 0.062 (0.117) | +0.01 | 0.010 | 0.903 | 0.943 | -0.040 | 0.572 |
| log response time (correct trials) | -0.920 (0.259) | -0.890 (0.262) | +0.12 | 0.052 | 0.177 | 0.303 | 0.040 | 0.244 |
| Congruency interference (log RT) | 0.063 (0.228) | 0.091 (0.218) | +0.09 | 0.031 | 0.690 | 0.690 | 0.091 | 0.160 |

#### 2.4 Go/No-Go Task

**Measures.** Cognitive control.

**Table S4:** Go/No-Go Task: descriptive statistics by treatment and model estimates. Cells are mean (SD) across participants of the participant-session mean.

| | Session means | | | Treatment | | | Diff. $\mathrm{SpO}_2$ | |
|---|---|---|---|---|---|---|---|---|
| Outcome | Normoxia | Hypoxia | $d_z$ | $d$ | $P$ | $P_{\mathrm{BH}}$ | $d$ | $P$ |
| Error rate | 0.022 (0.031) | 0.037 (0.039) | +0.34 | 0.219 | 0.010 | 0.031 | 0.263 | 0.000 |
| log response time (Go trials) | -1.053 (0.124) | -1.005 (0.126) | +0.33 | 0.163 | 0.000 | 0.000 | 0.082 | 0.020 |

#### 2.5 Psychomotor Vigilance Task

**Measures.** Sustained attention; vigilance; reaction time.

**Table S5:** Psychomotor Vigilance Task: descriptive statistics by treatment and model estimates. Cells are mean (SD) across participants of the participant-session mean.

| | Session means | | | Treatment | | | Diff. $\mathrm{SpO}_2$ | |
|---|---|---|---|---|---|---|---|---|
| Outcome | Normoxia | Hypoxia | $d_z$ | $d$ | $P$ | $P_{\mathrm{BH}}$ | $d$ | $P$ |
| False-start rate | 0.017 (0.033) | 0.029 (0.042) | +0.31 | 0.217 | 0.032 | 0.071 | 0.357 | 0.006 |
| log response time | -0.925 (0.189) | -0.878 (0.270) | +0.16 | 0.149 | 0.000 | 0.000 | 0.151 | 0.000 |

#### 2.6 N-back Task

**Measures.** Working-memory.

**Table S6:** N-back Task: descriptive statistics by treatment and model estimates. Cells are mean (SD) across participants of the participant-session mean.

| | Session means | | | Treatment | | | Diff. $\mathrm{SpO}_2$ | |
|---|---|---|---|---|---|---|---|---|
| Outcome | Normoxia | Hypoxia | $d_z$ | $d$ | $P$ | $P_{\mathrm{BH}}$ | $d$ | $P$ |
| Error rate | 0.112 (0.081) | 0.131 (0.085) | +0.19 | 0.096 | 0.037 | 0.071 | 0.099 | 0.015 |
| log response time | -0.105 (0.035) | -0.111 (0.050) | -0.12 | -0.024 | 0.413 | 0.620 | -0.008 | 0.744 |
| Discrimination index $P_r$ (hit $-$ false alarm) | 0.610 (0.245) | 0.566 (0.217) | -0.18 | -0.191 | 0.159 | 0.211 | -0.251 | 0.038 |
| Hit rate | 0.636 (0.226) | 0.601 (0.185) | -0.17 | -0.173 | 0.182 | – | -0.209 | 0.076 |
| False-alarm rate | 0.027 (0.044) | 0.035 (0.076) | +0.10 | 0.136 | 0.418 | – | 0.254 | 0.085 |

#### 2.7 Digit Span

**Measures.** Working memory.

**Table S7:** Digit Span: descriptive statistics by treatment and model estimates. Cells are mean (SD) across participants of the participant-session mean.

| | Session means | | | Treatment | | | Diff. $\mathrm{SpO}_2$ | |
|---|---|---|---|---|---|---|---|---|
| Outcome | Normoxia | Hypoxia | $d_z$ | $d$ | $P$ | $P_{\mathrm{BH}}$ | $d$ | $P$ |
| Error rate | 0.141 (0.127) | 0.176 (0.125) | +0.33 | 0.151 | 0.016 | 0.042 | 0.202 | 0.000 |
| log response time | 1.195 (0.200) | 1.184 (0.241) | -0.06 | -0.025 | 0.531 | 0.671 | -0.017 | 0.609 |

#### 2.8 Digit Symbol Substitution

**Measures.** Processing speed; working memory.

**Table S8:** Digit Symbol Substitution: descriptive statistics by treatment and model estimates. Cells are mean (SD) across participants of the participant-session mean.

| | Session means | | | Treatment | | | Diff. $\mathrm{SpO}_2$ | |
|---|---|---|---|---|---|---|---|---|
| Outcome | Normoxia | Hypoxia | $d_z$ | $d$ | $P$ | $P_{\mathrm{BH}}$ | $d$ | $P$ |
| Error rate | 0.026 (0.027) | 0.052 (0.076) | +0.34 | 0.248 | 0.000 | 0.001 | 0.252 | 0.000 |
| log response time | 0.489 (0.226) | 0.518 (0.278) | +0.12 | -0.047 | 0.055 | 0.110 | -0.027 | 0.224 |

#### 2.9 Raven’s Progressive Matrices

**Measures.** Fluid reasoning.

**Table S9:** Raven’s Progressive Matrices: descriptive statistics by treatment and model estimates. Cells are mean (SD) across participants of the participant-session mean.

| | Session means | | | Treatment | | | Diff. $\mathrm{SpO}_2$ | |
|---|---|---|---|---|---|---|---|---|
| Outcome | Normoxia | Hypoxia | $d_z$ | $d$ | $P$ | $P_{\mathrm{BH}}$ | $d$ | $P$ |
| Error rate | 0.251 (0.158) | 0.272 (0.187) | +0.14 | 0.092 | 0.043 | 0.071 | 0.155 | 0.000 |
| log response time | 2.932 (0.230) | 2.831 (0.375) | -0.28 | -0.156 | 0.000 | 0.000 | -0.097 | 0.002 |

#### 2.10 Card Sorting Task

**Measures.** Cognitive flexibility; working memory; learning rate.

**Table S10:** Card Sorting Task: descriptive statistics by treatment and model estimates. Cells are mean (SD) across participants of the participant-session mean.

| | Session means | | | Treatment | | | Diff. $\mathrm{SpO}_2$ | |
|---|---|---|---|---|---|---|---|---|
| Outcome | Normoxia | Hypoxia | $d_z$ | $d$ | $P$ | $P_{\mathrm{BH}}$ | $d$ | $P$ |
| Error rate | 0.458 (0.198) | 0.457 (0.203) | -0.00 | 0.002 | 0.943 | 0.943 | 0.098 | 0.000 |
| log response time | 0.731 (0.501) | 0.642 (0.380) | -0.20 | -0.116 | 0.000 | 0.000 | -0.029 | 0.101 |

#### 2.11 Cognitive Reflection Test

**Measures.** Reflective reasoning; override of an intuitive lure.

**Table S11:** Cognitive Reflection Test: descriptive statistics by treatment and model estimates. Cells are mean (SD) across participants of the participant-session mean.

| | Session means | | | Treatment | | | Diff. $\mathrm{SpO}_2$ | |
|---|---|---|---|---|---|---|---|---|
| Outcome | Normoxia | Hypoxia | $d_z$ | $d$ | $P$ | $P_{\mathrm{BH}}$ | $d$ | $P$ |
| Error rate | 0.478 (0.349) | 0.556 (0.361) | +0.29 | 0.310 | 0.007 | 0.113 | 0.184 | 0.063 |
| log response time | 3.272 (0.453) | 3.236 (0.499) | -0.07 | -0.055 | 0.559 | 0.671 | -0.058 | 0.500 |
| Intuitive-error rate | 0.344 (0.300) | 0.439 (0.322) | +0.30 | 0.310 | 0.015 | 0.071 | 0.231 | 0.034 |
| Non-intuitive-error rate | 0.133 (0.214) | 0.117 (0.211) | -0.06 | -0.085 | 0.596 | 0.681 | -0.077 | 0.585 |

#### 2.12 Ishihara Colour Vision Test

**Measures.** Chromatic discrimination.

**Table S12:** Ishihara Colour Vision Test: descriptive statistics by treatment and model estimates. Cells are mean (SD) across participants of the participant-session mean.

| | Session means | | | Treatment | | | Diff. $\mathrm{SpO}_2$ | |
|---|---|---|---|---|---|---|---|---|
| Outcome | Normoxia | Hypoxia | $d_z$ | $d$ | $P$ | $P_{\mathrm{BH}}$ | $d$ | $P$ |
| Error rate | 0.226 (0.208) | 0.307 (0.262) | +0.37 | 0.237 | 0.000 | 0.001 | 0.279 | 0.000 |
| log response time | 0.302 (0.238) | 0.310 (0.299) | +0.03 | 0.018 | 0.690 | 0.690 | 0.103 | 0.013 |

### 3 Economic preference measures

**Table S13:** Economic preference measures. Each is elicited once per session, apart from the two staircases, which are five binary choices. $d_z$ is the participant-level paired effect size; $d$ and $P$ are from the random-effects panel model with the treatment indicator.

| Measure | Domain | $d_z$ | $d$ | $P$ | $P_{\mathrm{BH}}$ |
|---|---|---|---|---|---|
| Boxes opened (risk) | Risk | +0.30 | +0.328 | 0.021 | 0.135 |
| Trust, self-report (T16) | Trust | -0.38 | -0.294 | 0.004 | 0.048 |
| Trust game transfer (T24) | Trust | +0.06 | +0.043 | 0.664 | 0.785 |
| Altruism, self-report (A10) | Altruism | +0.07 | +0.077 | 0.575 | 0.747 |
| Altruism, donation (A11) | Altruism | +0.28 | +0.182 | 0.031 | 0.135 |
| Risk, self-report (R3) | Risk | -0.12 | -0.117 | 0.362 | 0.674 |
| Neg. reciprocity, self-report (NR1) | Neg. reciprocity | -0.09 | -0.108 | 0.467 | 0.674 |
| Neg. reciprocity, min. offer (NR10) | Neg. reciprocity | +0.14 | +0.147 | 0.277 | 0.674 |
| Pos. reciprocity, gift (PR9) | Pos. reciprocity | -0.10 | -0.085 | 0.426 | 0.674 |
| Pos. reciprocity, return (PR11-4) | Pos. reciprocity | +0.13 | +0.130 | 0.330 | 0.674 |
| Patience, self-report (D4) | Patience | -0.04 | -0.043 | 0.746 | 0.808 |
| Risk staircase, switching row (R2) | Risk | +0.03 | +0.023 | 0.845 | 0.845 |
| Discounting staircase, switching row (D2) | Discounting | +0.11 | +0.074 | 0.403 | 0.674 |

### 4 Big Five Inventory

**Table S14:** Big Five Inventory. $k$ is the number of items in the scale with the number reverse-keyed in brackets; $\alpha$ is Cronbach's alpha under normoxia and hypoxia. Scores are the mean item response on the 1–5 scale. $d$ and $P$ are from the random-effects panel model.

| | | | Session means | | | Treatment | | | Diff. $\mathrm{SpO}_2$ | |
|---|---|---|---|---|---|---|---|---|---|---|
| Trait | $k$ | $\alpha$ N/H | Normoxia | Hypoxia | $d_z$ | $d$ | $P$ | $P_{\mathrm{BH}}$ | $d$ | $P$ |
| Extraversion | 8 (3) | 0.85 / 0.82 | 3.07 (0.80) | 3.07 (0.77) | +0.00 | +0.000 | 1.000 | 1.000 | +0.028 | 0.648 |
| Agreeableness | 9 (4) | 0.67 / 0.64 | 3.72 (0.53) | 3.79 (0.53) | +0.19 | +0.127 | 0.159 | 0.264 | +0.127 | 0.116 |
| Conscientiousness | 9 (4) | 0.72 / 0.82 | 3.48 (0.60) | 3.55 (0.68) | +0.25 | +0.114 | 0.054 | 0.238 | +0.127 | 0.015 |
| Neuroticism | 8 (3) | 0.77 / 0.74 | 2.93 (0.68) | 2.87 (0.67) | -0.16 | -0.089 | 0.219 | 0.274 | -0.139 | 0.030 |
| Openness | 10 (2) | 0.66 / 0.66 | 3.50 (0.53) | 3.58 (0.54) | +0.22 | +0.141 | 0.095 | 0.238 | +0.119 | 0.120 |

No trait changes reliably under the treatment contrast; the smallest $P$ is 0.054 for conscientiousness. Conscientiousness ($P = 0.015$) and neuroticism ($P = 0.030$) are significant under the dose specification, but neither survives correction within the five-trait family ($P_{\mathrm{BH}} = 0.076$ for both).

### References


Alós-Ferrer, C., Garagnani, M., and Hügelschäfer, S. (2016). Cognitive reflection, decision biases, and response times. *Frontiers in Psychology*, 7.

Basner, M. and Dinges, D. F. (2011). Maximizing sensitivity of the psychomotor vigilance test (PVT) to sleep loss. *Sleep*, 34(5):581–591.

Benet-Martínez, V. and John, O. P. (1998). Los cinco grandes across cultures and ethnic groups: Multitrait-multimethod analyses of the Big Five in Spanish and English. *Journal of Personality and Social Psychology*, 75(3):729–750.

Crosetto, P. and Filippin, A. (2013). The “bomb” risk elicitation task. *Journal of risk and uncertainty*, 47(1):31–65.

Eriksen, B. A. and Eriksen, C. W. (1974). Effects of noise letters upon the identification of a target letter in a non-search task. *Perception & Psychophysics*, 16:143–149.

Falk, A., Becker, A., Dohmen, T., Huffman, D., and Sunde, U. (2023). The preference survey module: A validated instrument for measuring risk, time, and social preferences. *Management Science*, 69(4):1935–1950.

Greve, K. W. (2001). The WCST-64: A standardized short-form of the Wisconsin card sorting test. *The Clinical Neuropsychologist*, 15(2):228–234.

Jaeger, J. (2018). Digit symbol substitution test: The case for sensitivity over specificity in neuropsychological testing. *Journal of Clinical Psychopharmacology*, 38(5):513–519.

Jaeggi, S. M., Schmid, C., Buschkuehl, M., and Perrig, W. J. (2008). Differential age effects in load-dependent memory processing. *Aging, Neuropsychology, and Cognition*, 16(1):80–102.

Jones, G. A. and Macken, W. J. (2015). Questioning short-term memory and its measurement: Why digit span measures long-term associative learning. *Cognition*, 144:1–13.

Raven, J., Raven, J. C., and Court, J. H. (1998). *Manual for Raven’s Progressive Matrices and Vocabulary Scales. Section 4: The Advanced Progressive Matrices*. Harcourt Assessment, San Antonio, TX.

Roach, R. C., Hackett, P. H., Oelz, O., Bärtsch, P., Luks, A. M., MacInnis, M. J., and Lake Louise AMS Score Consensus Committee (2018). The 2018 Lake Louise acute mountain sickness score. *High Altitude Medicine & Biology*, 19(1):4–6.

Stroop, J. R. (1935). Studies of interference in serial verbal reactions. *Journal of Experimental Psychology*, 18(6):643–662.

Verbruggen, F. and Logan, G. D. (2008). Automatic and controlled response inhibition: Associative learning in the go/no-go and stop-signal paradigms. *Journal of Experimental Psychology: General*, 137(4):649–672.
